# Novel preservation solution attenuates regulated renal cell death in *ex vivo* and *in vitro* settings of transplant

**DOI:** 10.64898/2026.12.14.773790

**Authors:** Jiashi Sun, Shifan Zhu, Xiangfeng Liu, Jifeng Zou, Zhengwei Xue, Zhigang Qin, Ling Jiang, Jade Philips, Jingyi Xi, Jianbo Ma, Jieyu Li, Guanlei Liu, Yirong Li, Ziheng Yang, Xiao Li, Ya Xiao, Jianteng Gu, Qian Chen, Daqing Ma

## Abstract

**Background:** Donation after circulatory death (DCD) kidneys are highly susceptible to ischemia reperfusion (IR) injury and effective strategies to improve renal graft preservation are urgently needed.

**Method:** A novel preservation solution containing dexmedetomidine (Dex) and xenon (Xe), argon (Ar), or both were used to preserve *ex vivo* kidneys from DCD pigs at 4 °C for 24 or 72 h and were then evaluated for tissue morphology, oxidative stress, and regulated cell death. *In vitro*, human kidney proximal tubular epithelial cells (HK-2) were subjected to hypothermic hypoxia in the selected solution for 24 h and subsequently co-cultured with macrophages derived from human leukemia monocytic cell line during 24 h of reoxygenation.

**Results:** The novel preservation solution supplemented with 0.1 nM Dex and 50% Ar provided the greatest protection in the *ex vivo* setting, improving histological integrity and reducing oxidative stress, apoptosis, and necroptosis during cold preservation. *In vitro*, this strategy attenuated the caspase-5, NLRP3 and HMGB1 expression in HK-2 cells, reduced regulated cell death and attenuated macrophage activation dysregulation.

**Conclusions:** The novel preserving solution reported here that significantly reduced cold-ischaemia induced injury in *ex vivo* and *in vitro* settings of renal translpant and its potential clinical application warrants further investigation.

## Introduction

Organ transplantation remains the definitive treatment for end-stage renal disease. However, the preservation and subsequent transplantation of kidneys from donation after circulatory death (DCD) are often compromised by ischemia reperfusion (IR) injury, a critical factor contributing to graft dysfunction and long-term transplant failure (1). During cold storage and reperfusion, the cessation and restoration of blood flow trigger a cascade of oxidative stress, and the release of damage associated molecular patterns (DAMPs), which significantly impair graft function (2). These endogenous danger signals initiate sterile inflammatory responses that amplify graft injury and influence subsequent immune activation (3). To expand the availability of kidney donor kidneys, efforts are focused on mitigating IR injury, thereby increasing the potential donor pool.

Among innate immune cells, macrophages play a critical role in transplant-associated inflammation (4). Tissue resident macrophages are rapidly activated following IR injury, and recipient peripheral macrophages are recruited into the graft, collectively inducing early inflammatory response (5). Macrophages are highly plastic and can polarize into pro-inflammatory M1 or anti-inflammatory M2 phenotype, depending on the microenvironment (6). During IR injury, macrophages sense DAMPs through pattern recognition receptors (PRRs), leading to pro-inflammatory cytokines production and a pathological shift toward M1 state (7), resulting in sustained inflammation and exacerbating kidney injury. Macrophage activation status critically influences graft long term outcome (8). Restoring macrophage immune homeostasis during organ preservation and reperfusion may represent a pivotal intervention point in transplant immunopathology (9).

Dexmedetomidine (Dex), a selective α_2_-adrenergic receptor agonist, exhibits potent immunomodulatory and anti-inflammatory properties (10, 11). Notably, Dex has been reported to regulate macrophage activation state from the pro-inflammatory M1 phenotype towards the anti-inflammatory M2 phenotype (12), potentially promoting tissue repair and reducing IR injury. Argon (Ar), a noble gas has demonstrated antioxidant and cytoprotective properties in preclinical IR injury models (13, 14), and improved the quality of liver graft preservation through antioxidant property (14). However, whether Dex and Ar co-supplementation during organ preservation can cooperatively suppress immune-related inflammation and improve graft resilience in the setting of DCD transplantation remains unknown. Using an *ex vivo* DCD kidney cold preservation model based on an preservation solution and *an in vitro* tubular epithelial-macrophage co-culture system, we investigated whether Dex and Ar supplementation during cold preservation attenuates IR injury and thereby enhance renal graft quality.

## Method Pig study

### Ex vivo DCD Kidney graft cold preservation

The DCD model was adapted from previously established protocols (15). Briefly, animals (n = 5) were fasted for 8 hours and subcutaneously injected with midazolam (Pfizer, New York, USA) for sedation (16). They were then admitted to the animal operating room and monitored noninvasively for blood pressure and electrocardiogram. A peripheral intravenous line was established, and oxygen was given *via* face mask. After general anesthesia induction with 20 ug/kg atropine (Mingsheng Medicine, Zhejiang, China), 2 mg/kg propofol (AstraZeneca, Cambridge, UK), and 1 ug/kg fentanyl (Renfu Medicine, Hubei, China), circulatory death was induced by intravenous injection of 600 mg propofol and 10 mg atracurium (Hengrui Medicine, Jiangsu, China). A clamshell thoracotomy was performed to facilitate blood venting *via* the left atrial appendage. The circulation vascular flushed with 3000 mL saline containing 30000 IU heparin *via* catheters inserted into the left atrial appendage, precaval, and postcava. Following a 30 min period of *in situ* warm ischemia at room temperature, the kidneys were harvested. Harvested kidneys were either immediately fixed in 4% paraformaldehyde (control group) or preserved in cold storage solutions at 4°C for either 24 or 72 h. The cold storage solutions were prepared (composition detailed in Table S1), subjected to quality control release testing (pH 7.38–7.42, osmolarity 315–325 mOsm, sterility per USP <71>; Fig. 1A and Fig. S1A), supplemented with 0.1 nM Dex (Sigma Aldrich, Poole, UK) and bubbled with 30%/50% Ar or 30%/50% Xe (Heruijia BioMed, Chongqing, China), 45% O_2_, 5% CO_2_ gas mixture at 0.5 L/min for 20 min in a gas washing bottle (ZAUBEE, Chengdu, China).

**Figure 1.**
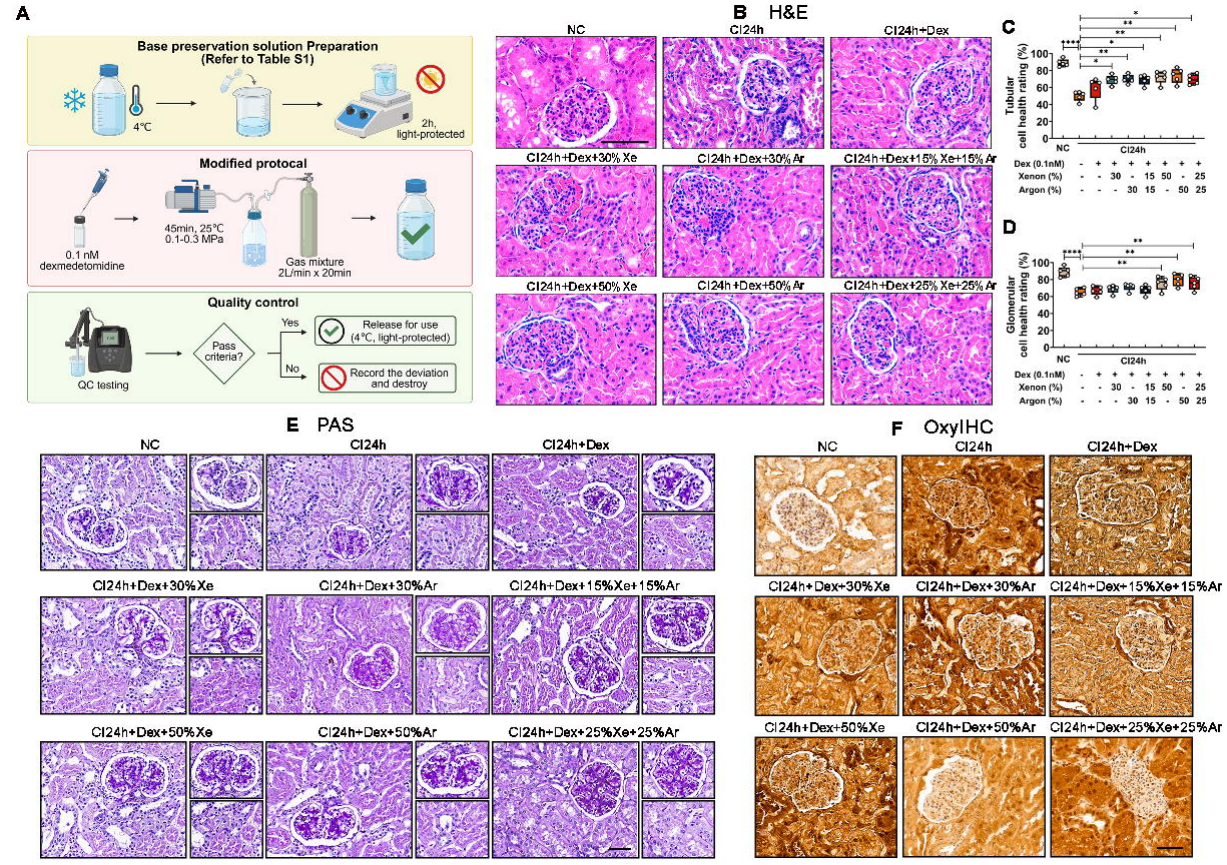
Dex and noble gases protected DCD Kidney morphology during cold preservation. **a** Schematic overview of preservation preparation and supplementation with Dex, Xe, Ar, or combinations. **b** H&E staining of kidney sections after 24 h cold ischemia (CI24h) with indicated treatments. **c** 24 h of tubular cell health rating **d** 24 h of glomerular cell health rating. **e** PAS staining of the kidney cold stored for 24 h with indicated treatments **f** OxyIHC staining of kidney section kidney cold stored for 24 h with indicated treatments. Data are presented as mean ± SD with individual data points overlaid n = 5. Scale bar = 200 μm. *p < 0.05, **p < 0.01, ***p < 0.001. DCD Donation after circulatory Death, Dex Dexmedetomidine, Xe Xenon, Ar Argon, CI cold ischemia, NC negative control

### Hematoxylin and Eosin (H&E) Staining

Formalin-fixed, paraffin-embedded kidney tissue sections were stained with H&E for morphological evaluation. Hematoxylin-stained nuclei (Sigma-Aldrich, Poole, UK), while eosin stained the extracellular matrix and cytoplasm (Sigma-Aldrich, Poole, UK). All sections were visualized under a widefield microscope at x 20 magnification (Zeiss Axio Observer, Germany).

For each section, 10 random fields were captured. Tubular and glomerular injury were scored by assessing 20 tubules and 2 glomeruli per field. Scores: 0: normal, 1: <10%, 2: 10–25%, 3: 25– 50%, 4: >50% area.

### PAS staining

Kidney paraffin sections (5 μm) were deparaffinized before staining. Glycogen was measured in kidney sections using a PAS staining kit (ab150680, Abcam, Cambridge, UK) according to the instructions of the manufacturer.

### OxyIHC oxidative stress assay

Oxidative stress of kidneys was measured using an OxyIHC Oxidative Stress Detection kit (S7450, EMD Millipore, Poole, UK) according to the instructions of the manufacturer.

### TUNEL assay

The kidney sections and HK2 cells were detected with TUNEL assay kit (25879, CST). TUNEL^+^ nuclei were visualized by green FITC fluorescence.

### Immunofluorescence

Kidney sections were fixed with 4% paraformaldehyde and subsequently permeabilized with 0.2% Triton X 100 for 10 min at room temperature. Sections were then washed with phosphate buffered saline (PBS) and blocked with 5% bovine serum albumin (BSA) for 30 min prior to incubation with primary antibodies. The following primary antibodies were applied overnight at 4 °C: anti-phosphorylated MLKL (1:100, Abcam), anti-GPX4 (1:200, Abcam). Following primary antibody incubation, sections were washed with PBS and incubated with the appropriate fluorophore-conjugated mouse or rabbit secondary antibodies for 1 h at room temperature in the dark. Negative control sections were incubated with secondary antibodies alone to assess background fluorescence. Slides were mounted using a DAPI-containing mounting medium (ab104139, Abcam). Images were acquired using an Olympus VS120 S6 slide scanner with identical exposure settings across all groups. Five sections were randomly selected, and whole-section fluorescence intensity was quantified using ImageJ software and normalized to non-cold-stored control samples.

### Cell Culture

Human kidney proximal tubule epithelial cells HK-2 (Institute of cell Biology, Chinese Academy of Sciences Shanghai, China) and the human monocytic cell line THP-1 (Institute of cell Biology, Chinese Academy of Sciences Shanghai, China) were maintained in RPMI 1640 medium (11875093, Gibco, Billings, USA) supplemented with 10% fetal bovine serum (A5256701, Gibco) and 100 U/mL penicillin-streptomycin (15140122, Gibco) at 37 °C in a humidified incubator with 5% CO_2_ until reaching confluence. THP-1 cells were differentiated into macrophage-like cells (M0) through treatment with 100 μM PMA (P8139, Sigma Aldrich) for 24 h.

To establish the hypothermic hypoxia-reoxygenation (HR) injury model(14), the culture medium was replaced with the cold preservation solution, and cells were incubated at 4°C for 24 h. Subsequently, the preservation solution was replaced with prewarmed complete medium, and cells were returned to 37 °C for reoxygenation for 6, 9, or 12 h, as indicated.

For the HK-2/THP-1 co-culture system, HK-2 cells were seeded onto 6.5 mm or 24 mm Transwell inserts (3470/3450, Corning, New York, USA) and subjected to hypothermic hypoxia for 24 h as described above. During the reoxygenation phase, THP-1 derived macrophages were added to the lower chamber.

For Dex and Ar treatment (DA), HK-2 cells were incubated with the preservation solution supplemented with 0.1 nM Dex, 50% Ar, 45% O_2_, and 5% CO_2_ and placed in an airtight chamber equilibrated with the same gas mixture at 4 °C for 24 h. Following hypothermic incubation, the preservation solution was replaced with prewarmed complete culture medium and cells were returned to a standard incubator and cultured at 37 °C for up to 24 h.

### Immunocytochemistry

Cells were fixed with 4% paraformaldehyde for 10 min at room temperature, followed by blocking with 5% bovine serum albumin (BSA) in PBS for 30 min. Cells were then incubated overnight at 4 °C with the following primary antibodies: NLRP3 (10 μg/mL; 768319, Invitrogen), HMGB1 (1:50; 3935, CST), caspase-5 (1:100; MA5-32356, Invitrogen), CD68 (1:200; 76437, CST), CD80 (1:50; MA5-42562, Invitrogen), CD206 (1:500; OB-PRB045, Oasisfarm), GSDMD (1:800; 69469, Cell Signaling Technology), Annexin V (1:200, 54043, CST), ASC (1:100; ab283684, Abcam), GPX4 (1:100; ab126066, Abcam), Apoptosis/Necroptosis Antibody Sampler Kit II (73966, CST), and ACSL4 (1:500; PA5-27137, Invitrogen). After which, cells were washed three times with PBS and subsequently incubated with the appropriate fluorophore conjugated mouse or rabbit secondary antibodies for 1 h at room temperature in the dark. Cells were then washed three times with PBS, mounted using a DAPI containing mounting medium, and imaged with a confocal laser scanning microscope (Leica SP5).

### Enzyme-linked immunosorbent assay (ELISA)

The concentrations of HMGB1, IL-6, IL-1β, and TNF-α in cell culture supernatants were quantified using commercially available ELISA kits according to the manufacturers’ instructions. HMGB1 levels were measured using the Human HMGB-1 ELISA Kit (EEL047, Thermo Fisher), IL-6 using the Human IL-6 ELISA Kit (BMS213-2, Thermo Fisher), IL-1β using the Human IL-1β Matched Antibody Pair Kit (ab217608, Abcam), and TNF-α using the Human TNF-α ELISA Kit (ab181421, Abcam).

### Western Blot

Cell cultures were harvested and homogenized to remove cellular debris. Protein lysates were denatured, and then equal amounts of protein (30 μg per sample) were resolved by SDS PAGE using NuPAGE 4-12% Bis-Tris gels. Proteins were subsequently transferred onto polyvinylidene difluoride (PVDF) membranes, which were blocked with 5% bovine serum albumin (BSA) in Tris-buffered saline containing 0.1% Tween 20 (TBST) for 1 h at room temperature. Membranes were incubated overnight at 4 °C with primary antibodies diluted 1:1000 in TBST, including the Apoptosis/Necroptosis Antibody Sampler Kit II (73966, CST), GPX4 (Abcam), ACSL4 (Abcam),

GSDMD (CST), caspase-1 (Invitrogen), caspase-4 (Invitrogen), caspase-5 (Invitrogen), NLRP3 (Invitrogen), ASC (Abcam), HMGB1 (Abcam), CD80 (Invitrogen), and CD206 (Oasisfarm). After washing, membranes were incubated with horseradish peroxidase (HRP) conjugated secondary antibodies for 1 h at room temperature. Glyceraldehyde 3-phosphate dehydrogenase (GAPDH; 3683s, CST) or β-actin (AC028, Abclonal, Wuhan, China) was used as the loading control. Immunoreactive bands were visualized using enhanced chemiluminescence reagents (Santa Cruz Biotechnology, Dallas, TX, USA).

### Statistical analysis

All numerical data were presented as mean ± standard deviation (SD) for normally distributed variables or median ± interquartile range if not normally distributed. Data are presented as bar charts and scatter plot as appropriate. Statistical analyses were performed using two-tailed Student’s *t*-test or one-way analysis of variance (ANOVA) for normally distributed variables, and Mann-Whitney U test or Kruskal-Wallis test for non-normally distributed variables. When ANOVA or Kruskal-Wallis tests indicated significant differences, Dunnett’s or Tukey’s post hoc tests were applied as appropriate (GraphPad Prism 10). A *P* value < 0.05 was considered to be of statistical significance.

## Result

### Dex and Ar improved renal morphology and reduced oxidative stress in cold-preserved DCD kidneys

The novel preservation solution (Figure 1A, Figure S1 and Table S1) supplemented with Dex, Xe, Ar, and their combinations were first compared in the *ex vivo* porcine kidney preservation model. Cold ischemia for 24 and 72 h (CI24h and CI72h) induced marked histological injury, including glomerular shrinkage, mesangial expansion, tubular epithelial swelling, and tubular luminal dilation (Fig. 1B, Fig. S1B). Both glomerular and tubular cell health ratings were significantly reduced following 24 and 72 h cold ischemia compared with normal control (NC) kidneys (p < 0.0001, p < 0.0001, p < 0.0001, p < 0.001 respectively; Fig. 1C, D, Fig. S1C, D). PAS staining showed accumulation of mesangial matrix and thickening of the glomerular basement membrane in both CI24h and CI72h groups compared with NC group. (Fig. 1E, Fig. S1E) Supplementation of the preservation solution with 0.1 nM Dex combined with noble gases significantly ameliorated cold ischemia-induced injury and 50% Ar markedly increased glomerular and tubular cell health ratings compared with cold ischemia alone (p < 0.01, p < 0.01, p < 0.05, p < 0.05 respectively; Fig. 1C D, Fig. S1C, D). In addition, OxyIHC staining demonstrated that Dex and 50% Ar supplementation significantly reduced oxidative stress in both CI24h and CI72h kidneys (Fig. 1F, Fig. S1F).

### Dex and Ar attenuated cold ischemia–induced apoptosis and necroptosis in DCD kidneys

TUNEL staining revealed a marked increase in apoptotic cells after 24 and 72 h cold ischemia compared with NC kidneys (both P < 0.001; Fig.2A, B, Fig. S2A, D). Necroptosis was assessed by phosphorylated MLKL (pMLKL) staining of renal cortex (Fig. 2C, Fig. S2B). After 24 and 72 h of cold storage, pMLKL expression was significantly elevated (both P < 0.001; Figure 2D, Fig. S2E), predominantly in tubular cells. Additionally, the central regulator of ferroptosis, GPX4, was upregulated in CI24h and CI72h kidneys (both P < 0.01; Fig. 2E, F, Fig. S2C, F). Supplementation of the preservation solution with 0.1 nM Dex combined with noble gases significantly reduced the number of TUNEL-positive cells and pMLKL fluorescence intensity (Fig. 2A–D, Fig. S2A, B, D, E). However, GPX4 expression was not significantly further altered by Dex and noble gases supplementation (Fig. 2E, F, Fig. S2C, F).

**Figure 2.**
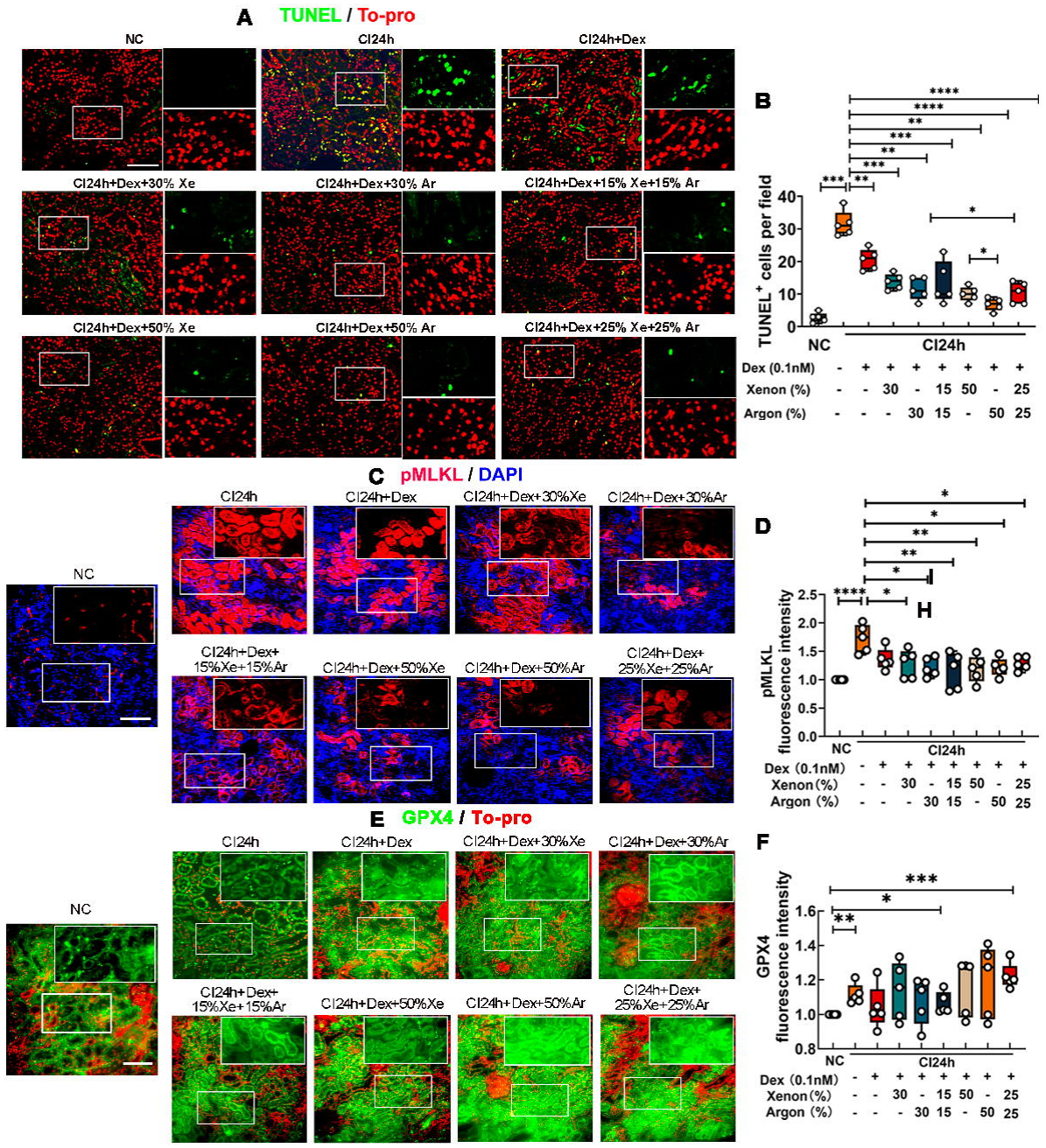
Dex and Ar suppress cold ischemia-induced apoptosis and necroptosis in DCD kidneys a. Immunofluorescence images of kidney sections for TUNEL (green)/To-pro (red) in kidney sections after 24 h cold ischemia (CI24h) with indicated treatments. **b** Quantification of TUNEL-positive cells per field **c** Immunofluorescence staining of pMLKL (red) with DAPI (blue) after 24 h cold ischemia (CI24h) with indicated treatments. **d** Average fluorescence intensity of pMLKL fluorescence intensity. **e** Immunofluorescence staining of GPX4 (green) with To-pro (red) after 24 h cold ischemia (CI24h) with indicated treatments. **f** Average fluorescence intensity of GPX4 fluorescence intensity. Bar graphs represent mean ± SD with individual data points overlaid. n = 5. Scale bar = 200 μm. *p < 0.05, **p < 0.01, ***p < 0.001. GPX4 Glutathione peroxidase 4, MLKL Mixed Lineage Kinase Domain-Like pseudokinase.

### Hypothermic hypoxia reoxygenation (HR) induced regulated cell death and inflammation in HK2 cells

HR induced multiple forms of regulated cell death in HK-2 cells. TUNEL staining showed only a few cell deaths after 24 h cold preservation (H24), whereas extensive cell death was found after 24 h cold preservation followed by 12 h reoxygenation (HR12) (Fig. 3A). The expression of cleaved caspase-3 (p19/p17) and caspase-8 (p10) increased in a reoxygenation time dependent manner (p < 0.001, p < 0.01, p < 0.01 respectively), and the full-length caspase-8 expression was decreased (p < 0.01), consistent with activation of apoptotic signaling (Fig. 3B-D). Ferroptosis was also induced, as evidenced by increased ACSL4 expression and decreased GPX4 expression in HK-2 cells after 12 h of reoxygenation (HR12) (p < 0.0001 and p < 0.001 respectively, Fig.3E-H). In addition, necroptosis-associated protein, pMLKL, accumulated at the plasma membrane after 12 h of reoxygenation (Fig. 3I), and increased phosphorylation of MLKL and RIP was confirmed by elevated pMLKL/tMLKL and pRIP/tRIP ratios (p < 0.001 and p < 0.0001 respectively, Fig. 3J–L). The pyroptosis-associated protein, GSDMD, was aggregated at the apical membrane after 12 h of reoxygenation (Fig. 4A). Western blot analysis further demonstrated increased total GSDMD and its N-terminal fragment, accompanied by time-dependent activation of caspase-1, caspase-4, and caspase-5 during reoxygenation (Fig. 4B-F).

**Figure 3.**
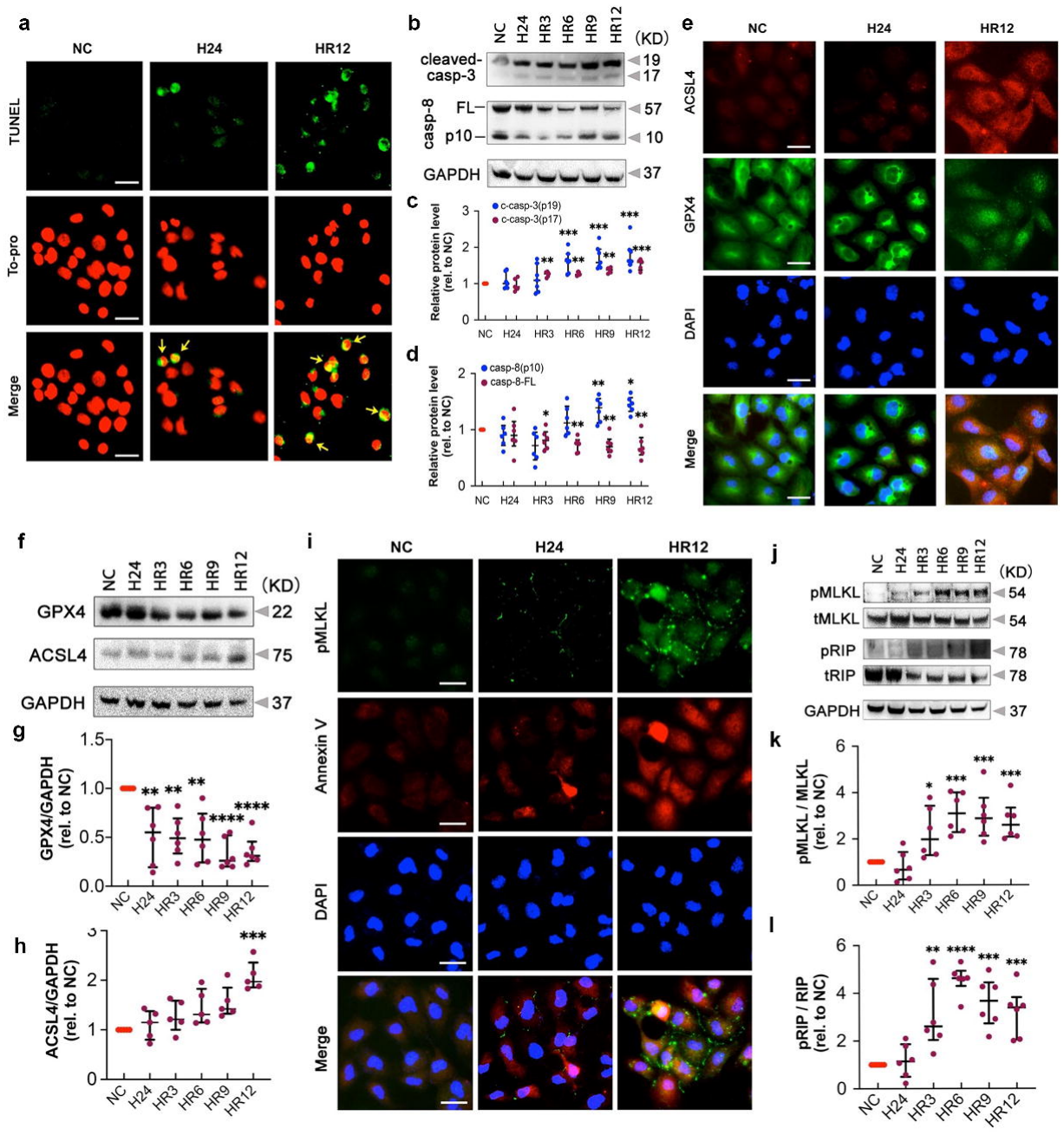
HR induces activation of multiple regulated cell death pathways in HK-2 cells. **a** TUNEL staining (green) and TO-PRO nuclear staining (red) in HK-2 cells under normal control (NC), 24 h hypothermic hypoxia (H24), and hypothermic hypoxia followed by 12 h reoxygenation (HR12). Arrows indicate TUNEL-positive nuclei. **b** immunoblots of cleaved caspase-3 (p19 and p17 fragments) and caspase-8 (full length and p10 fragment). Quantification of **c** cleaved caspase-3 (p19 and p17) and **d** caspase-8 full-length and p10 fragment protein levels relative to NC. **e** Immunofluorescence images of ACSL4 (red), GPX4 (green) in HK-2 cells under NC, H24, and HR12 conditions. **f** Immunoblots of GPX4 and ACSL4 protein expression at indicated time points following hypothermic hypoxia–reoxygenation. Quantification of **g** GPX4 **h** ACSL4 protein levels normalized to GAPDH and relative to NC. **i** Immunofluorescence images of phosphorylated MLKL (pMLKL, green), Annexin V (red) in HK-2 cells under NC, H24, and HR12 conditions, indicating necroptotic activation following reoxygenation. **j** Immunoblots showing pMLKL and RIP, along with total MLKL (tMLKL) and total RIP (tRIP). **k** Quantification of pMLKL normalized to total MLKL and relative to NC. **l** Quantification of phosphorylated RIP normalized to total RIP and relative to NC. GAPDH served as a loading control. Scatter plots represent mean ± SD with individual data points overlaid (n = 5). Nucleus were stained by DAPI (blue). Scale bar = 20 μm. *p < 0.05, **p < 0.01, ***p < 0.001. GPX4 Glutathione peroxidase 4, ACSL4 Acyl-CoA Synthetase Long Chain Family Member 4, MLKL Mixed Lineage Kinase Domain-Like pseudokinase, RIP Receptor-Interacting Protein Kinase 1, GAPDH Glyceraldehyde 3-phosphate dehydrogenase.

**Figure 4.**
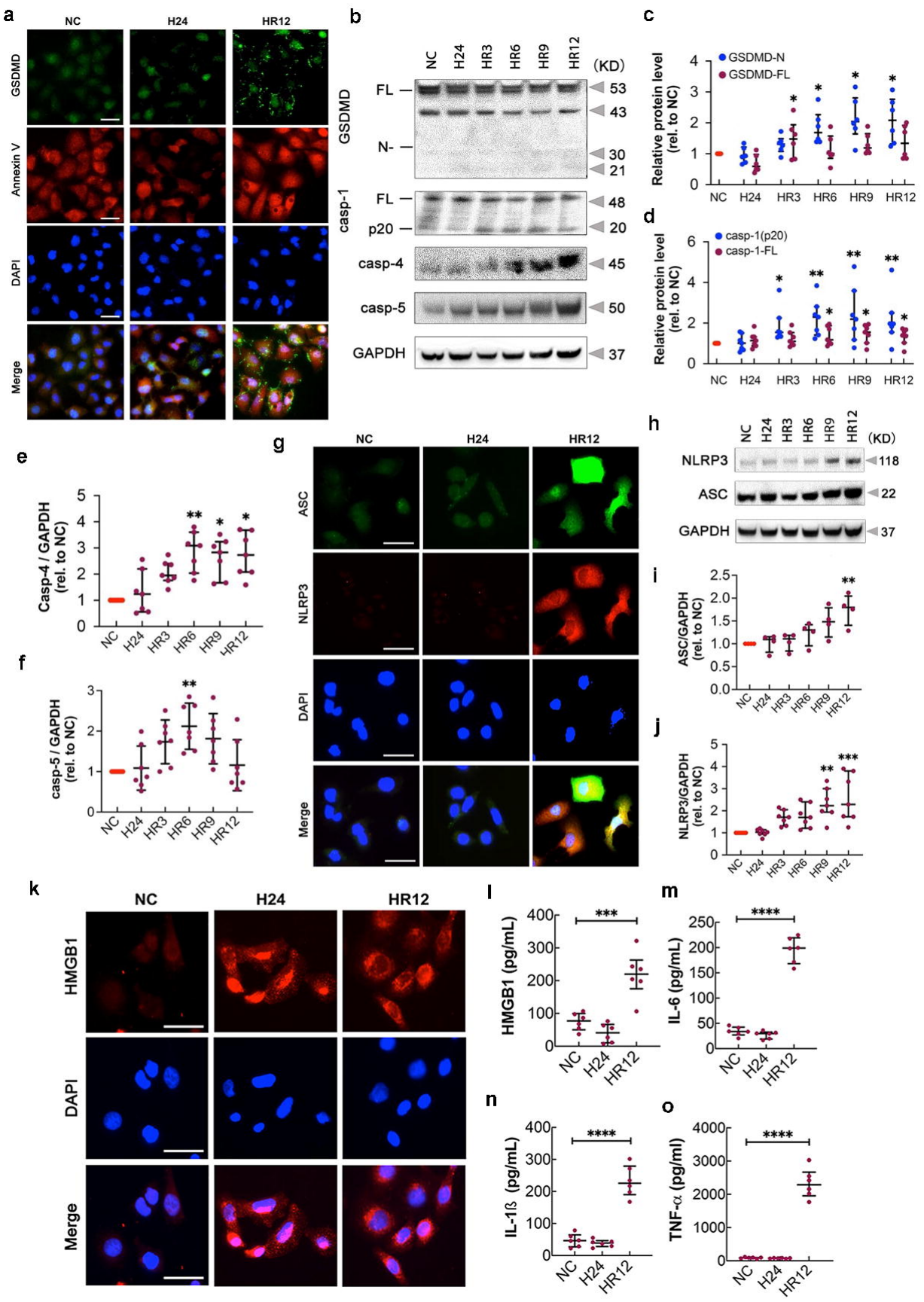
HR induces pyroptosis and inflammation in HK-2 cells a. Immunofluorescence images of GSDMD (green), Annexin V (red) in HK-2 cells. **b** Immunoblots showing GSDMD full-length (FL) and N-terminal fragment (N), caspase-1 (FL and p20), caspase-4, and caspase-5 protein expression at indicated time points following hypothermic hypoxia–reoxygenation. Quantification of **c** GSDMD (FL and N), **d** caspase-1 (FL and p20), **e** caspase-4, and **f** caspase-5 protein expression protein levels relative to NC. **g** Immunofluorescence images of ASC (green), NLRP3 (red) in HK-2 cells. **h** Immunoblots of NLRP3 and ASC protein expression at indicated time points following hypothermic hypoxia–reoxygenation. GAPDH served as a loading control. Quantification of **i** ASC and **j** NLRP3 protein levels normalized to GAPDH and relative to NC. **k** Representative immunofluorescence images of HMGB1 (red) in HK-2 cells. **l** Quantification of HMGB1 levels in culture supernatants measured by ELISA. Quantification of **m** IL-6, **n** IL-1β, and **o** TNF-α levels in culture supernatants measured by ELISA. Nucleus were stained by DAPI (blue). GAPDH served as a loading control. Scatter plots represent mean ± SD with individual data points overlaid (n = 5). Scale bar = 20 μm. *p < 0.05, **p < 0.01, ***p < 0.001. GSDMD, gasdermin D; ASC, apoptosis-associated speck-like protein containing a CARD; NLRP3, NOD-like receptor family pyrin domain containing 3; HMGB1, high-mobility group box 1.

The expression of NLRP3 and ASC increased during reoxygenation and reached the peak at 12 h (p < 0.001 and p < 0.01, separately; Fig. 4G-J). HMGB1 accumulated in the nucleus after 24 h cold preservation and subsequently translocated to the cytoplasm after 12 h of reoxygenation (Fig. 4K). ELISA analysis demonstrated significantly increased HMGB1 levels in the culture medium following reoxygenation (p < 0.001; Fig. 4L). In parallel, TNF-α, IL-1β, and IL-6 levels were significantly increased in the culture medium after reoxygenation compared with NC cells (all p < 0.0001; Fig. 4M-O).

### Dex and Ar restore macrophage activation dysregulation in the HK-2/THP-1 co-culture system

HK-2 cells were subjected to 24 h of cold preservation and subsequently co-cultured with THP-1 derived macrophages during the reoxygenation phase. Following 24 h of reoxygenation, THP-1 derived macrophages exhibited marked morphological changes consistent with activation. HR increased expression of both CD80 and CD206, with peak expression observed at HR24, indicating a state of macrophage activation dysregulation (Fig. 5A-C). In addition, a significant alteration in the CD206/CD80 ratio was detected at HR24, reflecting a relative shift toward an M1-like macrophage phenotype (Fig. 5D). Bright-field microscopy revealed a heterogeneous cell population consisting of rounded and elongated, spindle shaped cells; these morphological shifts became more pronounced after 36 h of reoxygenation (Fig. 5E). Treatment with Dex and Ar significantly reduced the HR induced upregulation of both CD80 and CD206 (Fig. 5F-H).

**Figure 5.**
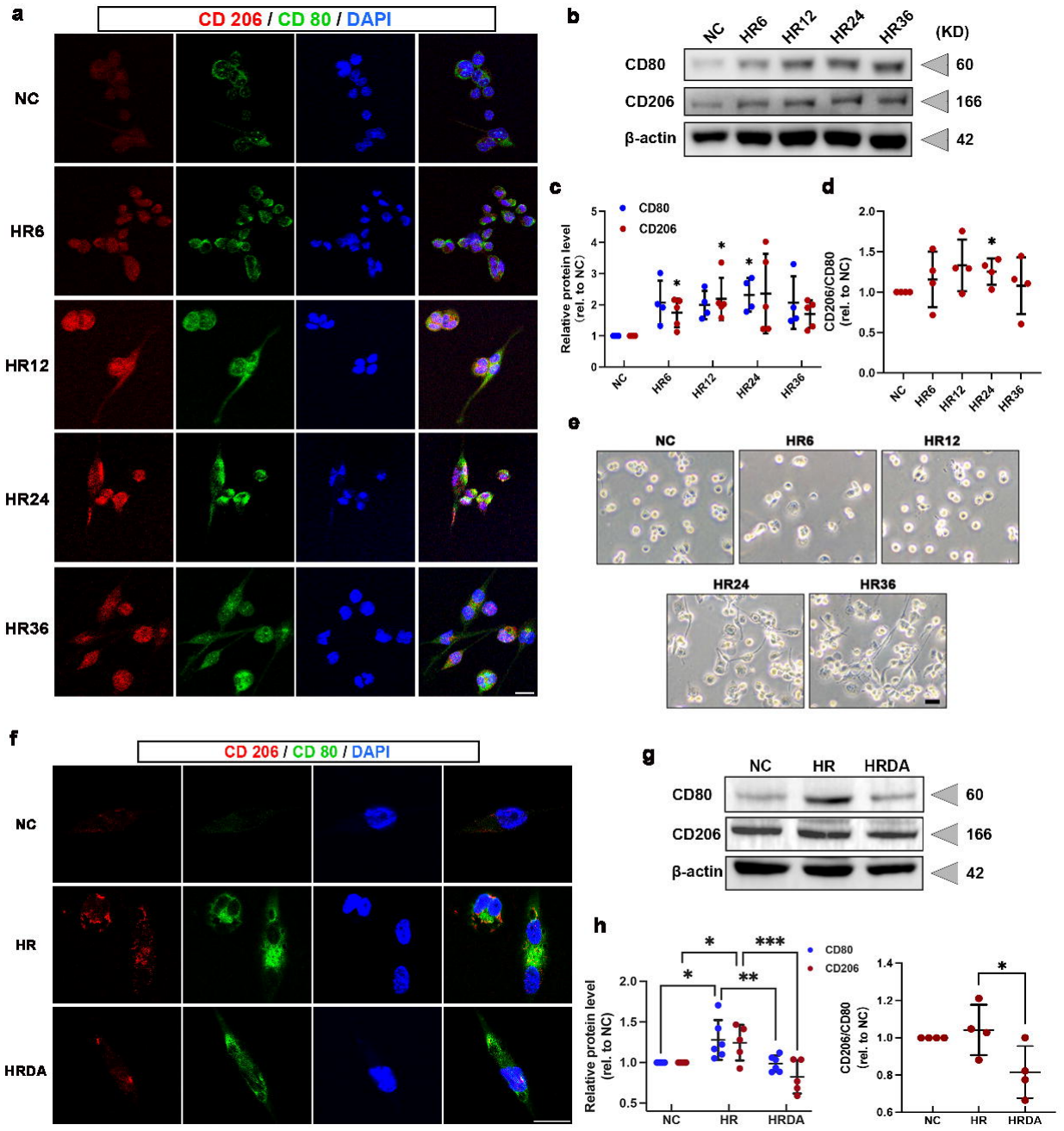
Dex and Ar restore macrophage polarisation imbalance in the HK-2/THP-1 co-culture system. **a** Immunofluorescence images of THP-1–derived macrophages stained for CD206 (red), CD80 (green). **b** Immunoblots showing CD80 and CD206 protein expression in macrophages. **c** Quantification of CD80 and CD206 protein levels normalized to β-actin and relative to NC across HR time points. **d** Quantification of the CD206/CD80 ratio across HR time points. **e** Bright field images showing morphological changes of THP-1–derived macrophages under normal control (NC) conditions and following co-cultured with HR HK2 cells for 6, 12, 24, and 36 h **f** Immunofluorescence images of macrophages stained for CD206 (red), CD80 (green) under NC, HR, and HR treated with Dex and Ar (HRDA) conditions. **g** Representative immunoblots showing CD80 and CD206 protein expression in macrophages under NC, HR, and HRDA conditions. **h** Quantification of CD80 and CD206 protein levels normalized to β-actin and relative to NC. **i** Quantification of the CD206/CD80 ratio under NC, HR, and HRDA conditions. Nucleus were stained by DAPI (blue). β-actin served as a loading control. Scatter plots represent mean ± SD with individual data points overlaid (n = 4-6). Scale bar = 20 μm. *p < 0.05, **p < 0.01, ***p < 0.001.

Importantly, Dex and Ar partially restored the HR-induced CD206/CD80 imbalance, shifting the ratio toward levels comparable to those observed in the controls (Fig. 5I).

### Dex and Ar reduce inflammatory responses in the HK-2/THP-1 co-culture system

In the HK-2/THP-1 co-culture HR model, TUNEL staining showed HR injury increased HK2 cell death (Fig.6A). HR injury markedly elevated NLRP3 expression in HK-2 cells (Fig. 6B). This was accompanied by a significant induction of caspase-5 expression and the cytoplasmic translocation of HMGB1 (Fig.6C-D). Notably, combined Dex and Ar treatment significantly reduced cell death and suppressed the expression of both caspase-5 and NLRP3 while limiting the cytoplasmic redistribution of HMGB1 compared to the HR group. These findings were corroborated by western blot analysis, which showed a significant reduction in caspase-5 and cytoplasmic HMGB1 protein levels following treatment. Although total HMGB1 protein expression exhibited a downward trend in response to Dex and Ar, this change did not reach statistical significance (Fig. 6E-G).

**Figure 6.**
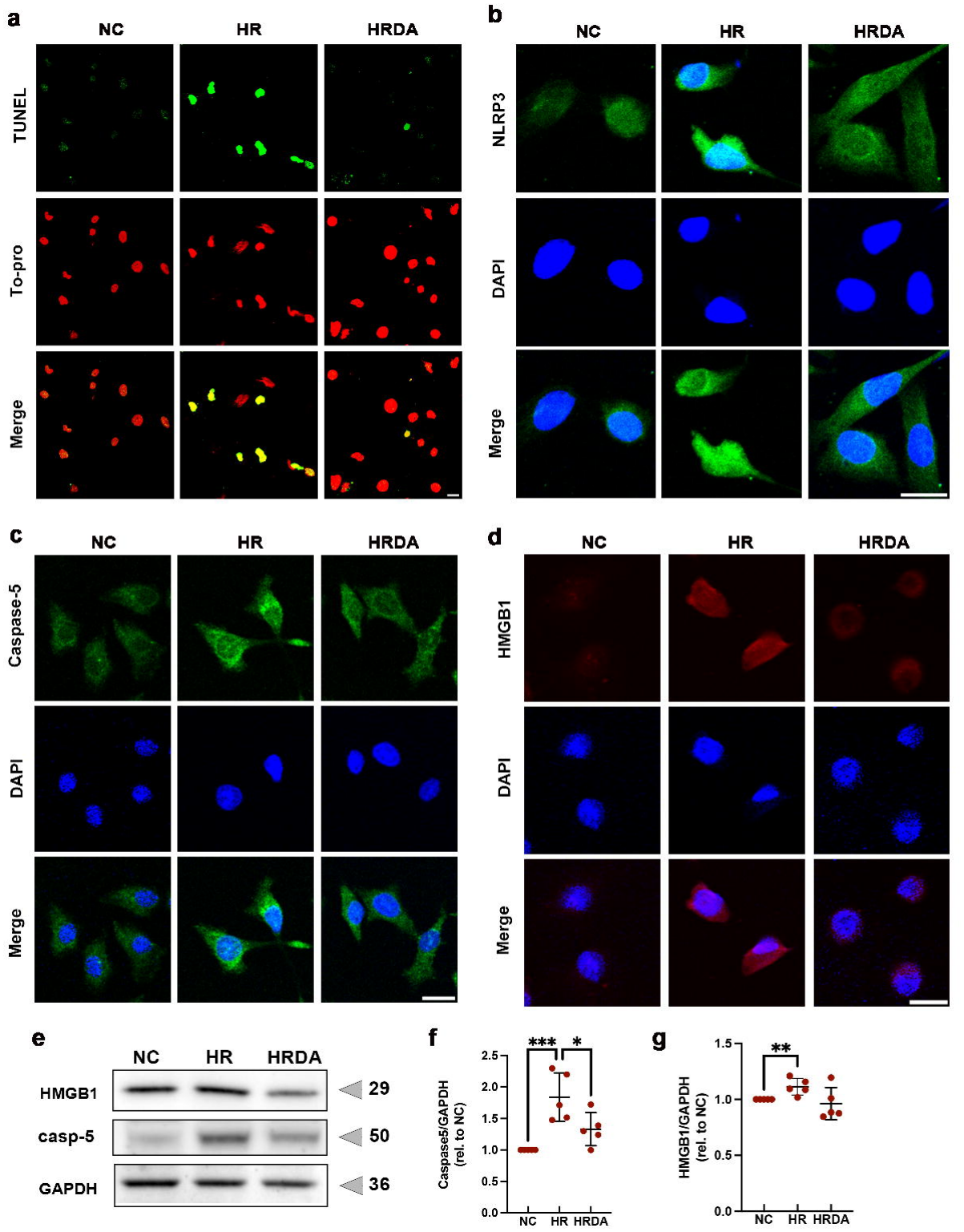
Dex and Ar attenuates cell death and inflammatory activation in an HK-2/THP-1 co-culture HR model a. TUNEL staining (green) and TO-PRO nuclear staining (red) in HK-2 cells. **b** Immunofluorescence images of caspase-5 (green) in HK-2 cells. **c** Immunofluorescence images of NLRP3 (green) in HK-2 cells. **d** Immunofluorescence images of HMGB1 (red) in HK-2 cells. **e** Immunoblots showing HMGB1 and caspase-5 protein expression in HK-2 cells. Quantification of **f** caspase-5 and **g** HMGB1 protein levels normalized to GAPDH and relative to NC. Nucleus were stained by DAPI (blue). GAPDH served as a loading control. Scatter plots represent mean ± SD with individual data points overlaid (n = 5). Scale bar = 20 μm. *p < 0.05, **p < 0.01, ***p < 0.001.

## Discussion

The present study demonstrated that DCD kidneys subjected to prolonged cold preservation exhibit significant structural damage, oxidative stress and regulated cell death. The novel preservation solution attenuated cold ischaemia-induced injury, as evidenced by improved histological integrity, preservation of tubular and glomerular architecture, and reduced apoptosis and necroptosis. In parallel, an *in vitro* HR co-culture model revealed that HK2 cells underwent substantial regulated cell death upon reoxygenation, involving activation of apoptotic, necroptotic, pyroptotic, and ferroptotic pathways. Treatment with Dex and Ar reduced cell death, attenuated the inflammatory response, and restored the dysregulated macrophage activation. Collectively, our findings indicate that the combination of Dex and Ar provides protection against renal IR injury through coordinated modulation of macrophage polarization and tubular cell death, highlighting its potential as a clinically translatable strategy to improve graft quality in kidney transplantation (Fig. 7).

**Figure 7:**
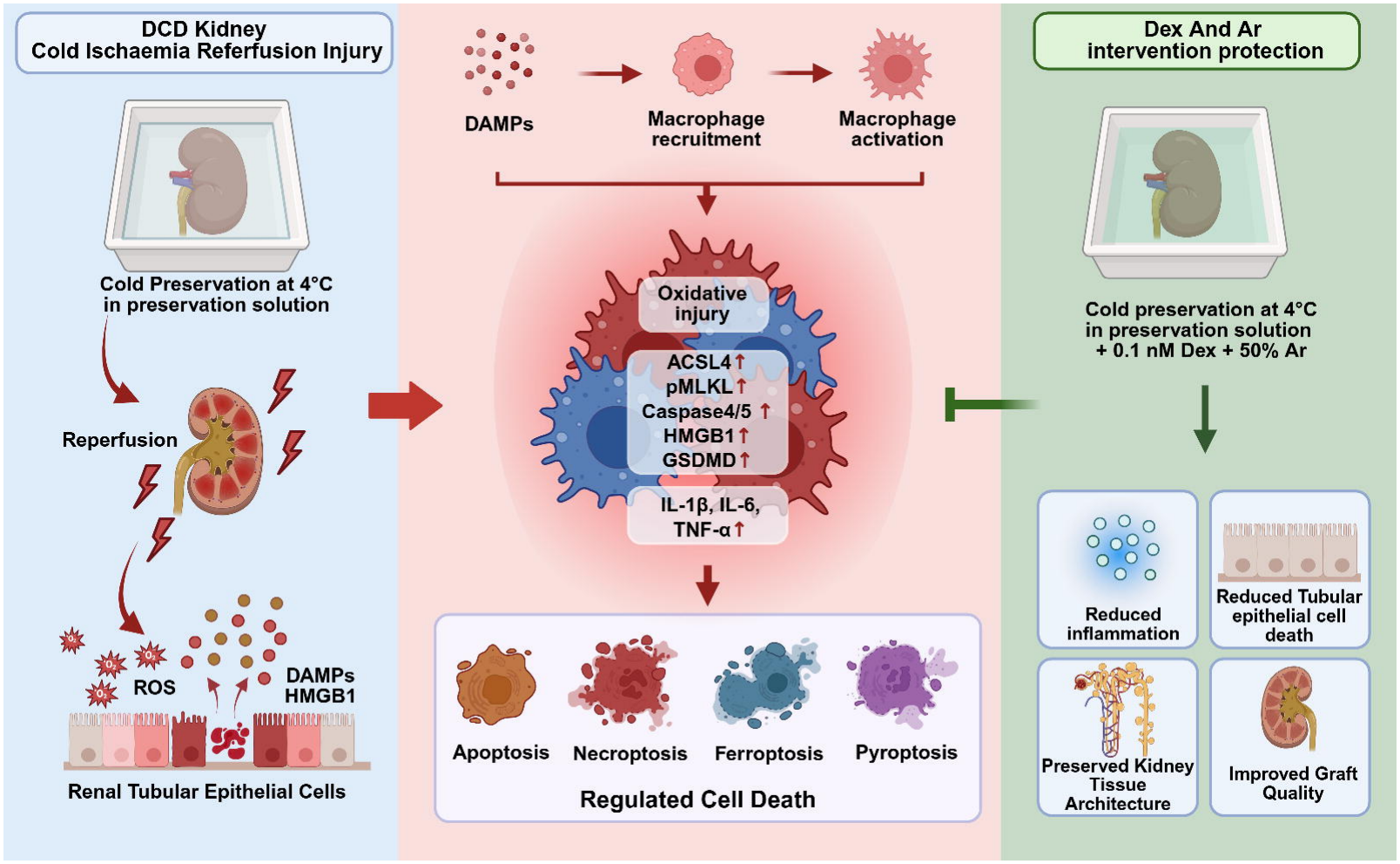
Schematic illustration of the protective mechanisms of the novel preservation solution supplemented with Dex and Ar during cold preservation of DCD kidneys. During cold preservation of DCD kidneys, IR injury induces oxidative stress and the release of DAMPs, including HMGB1, from renal tubular epithelial cells. These signals promote recruitment and activation of recipient macrophages, accompanied by increased caspase-4/5, NLRP3 inflammasome signaling, and elevated pMLKL, ACSL4, GSDMD, and HMGB1, together with increased IL-1β, IL-6, and TNF-α. thereby triggering regulated cell death in tubular epithelial cells, including apoptosis, necroptosis, ferroptosis, and pyroptosis. Supplementation of the preservation solution with 0.1 nM Dex and 50% Ar during cold preservation stage suppresses macrophage activation, reduces tubular epithelial cell death, preserves renal tissue architecture, and ultimately improves graft quality following transplantation.

During organ preservation and subsequent reperfusion, oxidative stress products accumulated during cold preservation are rapidly released, leading to tissue damage and the release of inflammatory cytokines and DAMPs (17). These signals promote the recruitment and activation of circulating macrophages (18), while the inflammatory microenvironment within the graft drives macrophage activation toward a pro-inflammatory M1 phenotype (7). This phenotypic shift further amplifies local inflammation, establishing a vicious cycle of immune-mediated tissue injury. To better investigate the role of immune-kidney interactions in IR injury, an HK-2/THP-1 co-culture model was established under HR conditions. This system mimics the post-reperfusion microenvironment, upon reoxygenation, HK-2 cells exhibited marked injury in the presence of activated THP-1 derived macrophages, accompanied by enhanced inflammatory signaling. Treatment with Dex and Ar significantly attenuated these injurious effects, restored macrophage activation state and reduced inflammatory activation within the co-culture system. These findings suggest that Dex and Ar may inhibit macrophage-driven inflammatory amplification.

Beyond the sedative and sympatholytic properties of α_2_-adrenergic receptor agonists (19, 20), Dex has demonstrated anti-inflammatory effects (21-23). This is achieved through modulation of innate immune signaling, including suppression of the TLR4/NF-κB (24, 25) pathway and the JAK2-STAT3 pathway (26, 27). Similarly, Ar has emerged as an organ protective agent, reported to exert anti-apoptotic effects by inhibiting caspase-9 activation and enhancing autophagic flux (28, 29). Previous studies suggested a role for Dex and Ar in regulating TXNIP translocation to mitigate ferroptosis (14). Notably, both agents independently inhibit TXNIP shuttling to the mitochondria.(14). While Dex and Ar protect against IR injury through distinct molecular mechanisms, their combined application may yield complementary benefits. In the present study, Dex and Ar treatment attenuated inflammatory activation, accompanied by suppression of Caspase-5 expression. Caspase-5 is an inflammatory caspase primarily involved in non-canonical inflammasome signaling and inflammatory amplification (30). Importantly, despite the suppression of Caspase-5, no significant change in GSDMD expression was observed. GSDMD is the key executioner of pyroptotic cell lysis, and its cleavage is required for membrane pore formation and inflammatory cell death (31). These findings suggest that the protective mechanisms of Dex and Ar may not induce a global blockade of pyroptosis at the execution phase. Instead, they support that the combination may primarily attenuate the inflammatory amplification loop rather than directly inhibiting pyroptotic cell death.

Macrophages play a central role in regulating the inflammatory response following IR injury, and their functional phenotype critically determines the balance between tissue damage and repair (32). During IR injury, the initial burst of oxidative stress and the massive release of DAMPs, such as HMGB1 from dying tubular epithelial cells, rapidly drive macrophages toward a pro-inflammatory M1 phenotype (33). The resulting surge of these pro-inflammatory cytokines, coupled with ongoing renal tissue damage, may create a vicious cycle that further exacerbates transplant injury (34). In the present study, Dex and Ar treatment significantly alleviated this activation dysregulation, reducing the predominance of M1-like while favoring an M2-like macrophage phenotype. This reprogramming of macrophage activation state suggests that Dex and Ar modulates immune effector functions rather than suppressing inflammatory signaling.

Several limitations of the present study should be acknowledged. First, although Dex and Ar treatment attenuated inflammatory activation in the HK-2/THP-1 co-culture system, more detailed investigations of regulated cell death pathways in HK-2 cells after combined treatment were not performed. Future studies should focus on a more comprehensive characterization of epithelial cell death programs. Second, while associations between macrophage activation state and tubular epithelial inflammatory injury were found, a causal relationship may not be established in the current study. It is likely that macrophage activation state and epithelial injury form a reciprocal, self-amplifying loop during IR injury, making it difficult to disentangle cause and effect relationships within the current experiment. Finally, THP-1 derived macrophages may not fully recapitulate the functional properties of primary macrophages (35). Despite these limitations, the present study provides mechanistic insight into how Dex combined with Ar mitigates DCD-associated renal IR injury by targeting macrophage driven inflammatory amplification. These findings support immune centered modulation as a promising strategy to improve graft quality and warrant further investigation in long term outcome graft survival towards clinical application.

## Conclusion

Our findings demonstrate that supplementing the preservation solution with 0.1 nM Dex combined with 50% Ar attenuates cold ischemia-induced injury in DCD kidneys during preservation. By coordinating the modulation of innate immune activation and regulated cell death pathways, this approach underscores the critical role of macrophage driven inflammation as an upstream therapeutic target. Collectively, these results highlight the strong translational potential of Dex and Ar co-administration as a highly viable optimization strategy to enhance graft quality and improve post-transplant outcomes *per se*.

## List of Abbreviations

ACSL4: Acyl-CoA synthetase long-chain family member 4
Ar: Argon
ASC: Apoptosis-associated speck-like protein containing a CARD
DAMPs: Damage-associated molecular patterns
DCD: Donation after circulatory death
Dex: Dexmedetomidine
GSDMD: Gasdermin D
GPX4: Glutathione peroxidase 4
HK-2: Human kidney proximal tubular epithelial cells
HR: Hypothermia-reoxygenation
HMGB1: High-mobility group box 1
IR: Ischemia-reperfusion
NLRP3: NOD-like receptor family pyrin domain containing 3
OxyIHC: Oxidative stress immunohistochemistry
pMLKL: Phosphorylated mixed lineage kinase domain-like protein
RCD: Regulated cell death
THP-1: Human monocytic leukemia cell line
TUNEL: Terminal deoxynucleotidyl transferase dUTP nick-end labeling
Xe: Xenon.

## Declarations

### Ethics approval and consent to participate

The study was approved by the Third Military Medical University Biomedical Ethics Committee (Approval No. AMUWEC20210209) and adhered to the International Guidelines for Animal Experimentation and followed the ARRIVE guidelines. Male Bama mini pigs (15-17 kg) were obtained from the Laboratory Animal Centre of Army Medical University, Chongqing, China.

### Consent for publication

Not applicable

### Data availability

The datasets used and/or analysed during the current study are available from the corresponding author upon reasonable request.

### Author contributions

D.M., Q.C., J.S., S.Z. conceptualized this study. J.S. and S.Z. designed the experiments. Experiments were performed by J.S., S.Z., Q.C., X.L., J.Z., Z.X., Z.Q., J.P., L.J., J.M., J. L., G.L., Y.L., Z.Y., and X.L.. J.S. and S.Z. interpreted and analyzed results. D.M., Q.C., J.G. and Y.X. supervised the work. J.S., S.Z. and Q.C. wrote the original manuscript and D.M., Q.C., J.S., S.Z. revised the manuscript. All authors read and approved the final manuscript.

## Acknowledgements

Not applicable.

