## Supplemental figure 1&#65292;2 Table1 for "Novel preservation solution attenuates regulated renal cell death in *ex vivo* and *in vitro* settings of transplant": Supplementary.docx

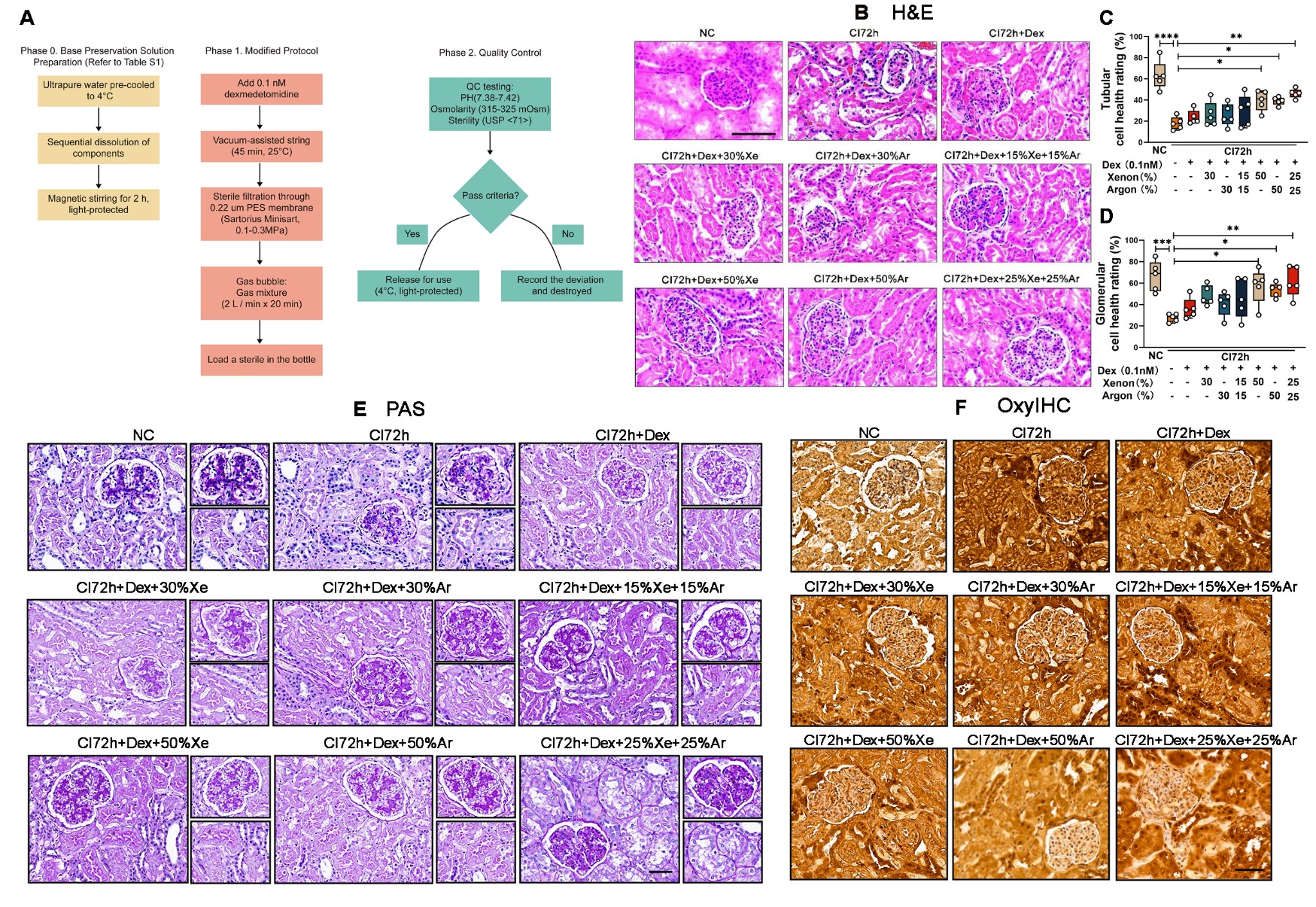

**Figure s1 Dex and noble gases protected DCD Kidney morphology during 72h cold preservation.**

**a** Schematic workflow of in-house preservation solution preparation and quality control. **b** H&E staining of kidney sections after 72 h cold ischemia (CI72h) with indicated treatments. **c** Tubular cell health rating. **d** Glomerular cell health rating**. e** PAS staining of kidney sections. **f** OxyIHC staining of kidney sections. Data are presented as mean ± SD with individual data points overlaid, n = 5. Scale bar = 200 μm (H&E, PAS, OxyIHC). *p < 0.05, **p < 0.01, ***p < 0.001, ****p < 0.0001. DCD donation after circulatory death, Dex dexmedetomidine, Xe xenon, Ar argon, CI cold ischemia, NC negative control, USP United States Pharmacopeia.

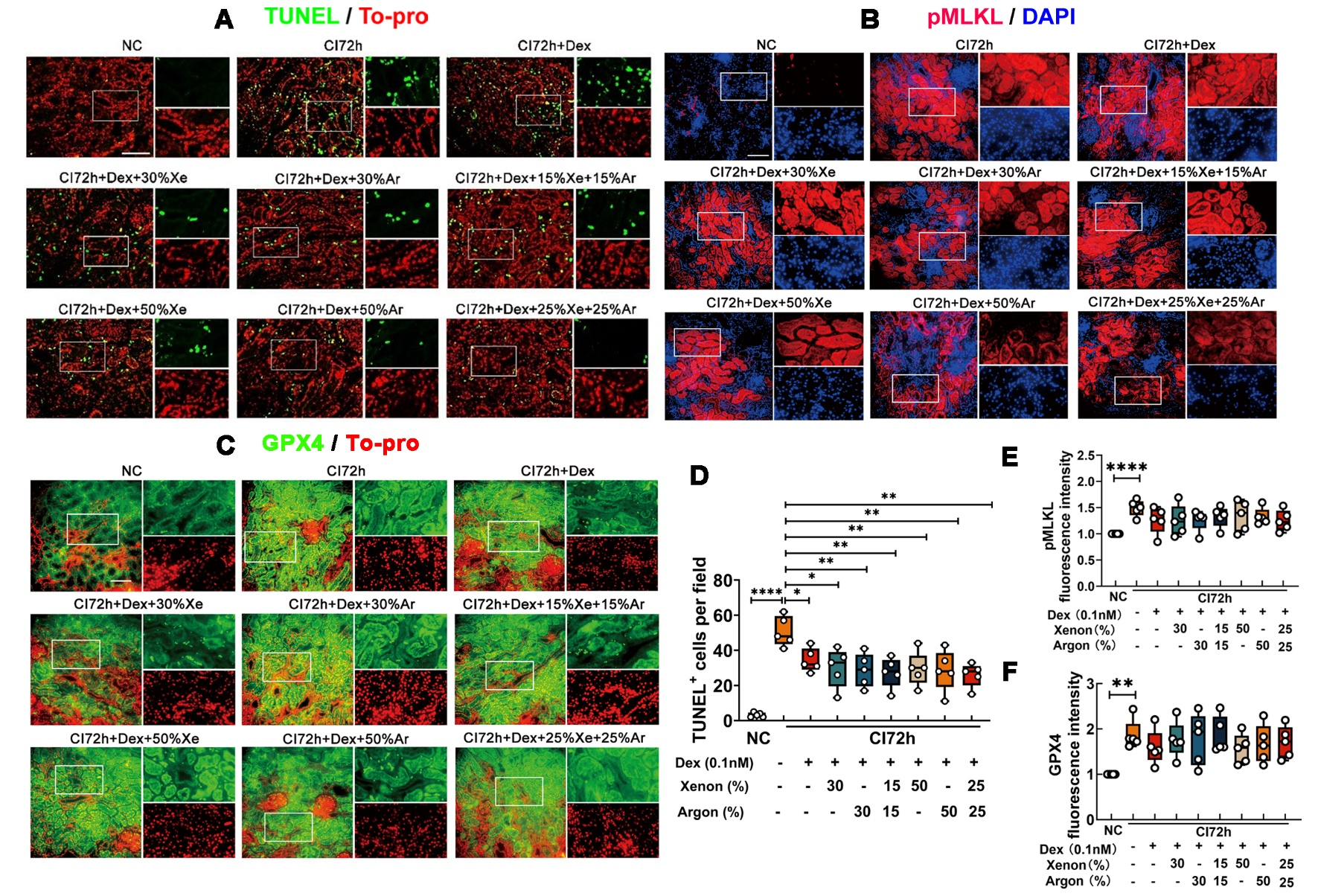
**Figure s2 Dex and Ar suppress 72h cold ischemia-induced apoptosis and necroptosis in DCD kidneys**

**a** Representative TUNEL (green)/To-pro (red) staining of kidney sections after 72 h cold ischemia (CI72h) with indicated treatments. **b** Quantification of TUNEL-positive cells per field. **c** Representative immunofluorescence images of pMLKL (red) with DAPI (blue) in the renal cortex. **d** Quantification of pMLKL fluorescence intensity. **e** Representative immunofluorescence images of GPX4 (green) with To-pro (red). **f** Quantification of GPX4 fluorescence intensity. Data are presented as mean ± SD with individual data points overlaid, n = 5. Scale bar = 50 μm. *p < 0.05, **p < 0.01, ***p < 0.001, ****p < 0.0001. Dex dexmedetomidine, Xe xenon, Ar argon, CI cold ischemia, NC negative control, GPX4 glutathione peroxidase 4, MLKL mixed lineage kinase domain-like pseudokinase, DAPI 4′,6-diamidino-2-phenylindole.

**Supplemental Table**

**Table S1. Composition of Organ Preservation Solution**

| **Component** | **Molecular Formula** | **Molecular Weight (g/mol)** | **Concentration** |
| --- | --- | --- | --- |
| Pentafraction | Polymer | ≥ 200 kDa | 50 g/L |
| Lactobionic Acid (as Lactone) | C_12_H_22_O_12_ | 358.3 | 100 mM |
| Potassium Phosphate monobasic | KH_2_PO_4_ | 136.1 | 25 mM |
| Magnesium Sulfate heptahydrate | MgSO_4_.7H_2_O | 246.5 | 5 mM |
| Raffinose pentahydrate | C_18_H_32_O_16_. 5H_2_O | 594.3 | 30 mM |
| Adenosine | C_10_H_13_N_5_O_4_ | 267.2 | 5 mM |
| Allopurinol | C_5_H_4_N_4_O | 136.1 | 1 mM |
| Total Glutathione | C_10_H_17_N | 307.3 | 3 mM |
| Potassium Hydroxide | KOH | 56.1 | 100 mM |
| Sodium hydroxide | NaOH | 40.0 | Add several until the pH is 7.4 |

Notes:

1. Solvent system: Sterile water for injection

2. Physicochemical parameters: pH 7.40±0.02, Osmolarity 320±5 mOsm/kg

3. Storage: Stored at 4°C protected from light, ≤24 hrs after opening
